# Deep Modeling of Regulating Effects of Small Molecules on Spermatogenesis-Associated Genes

**DOI:** 10.64898/2026.12.04.771404

**Authors:** Jiaying You, Justin YH. Chan, Ryan Flannigan, Artem Cherkasov

## Abstract

Infertility affects 15% of couples worldwide, and male factors can contribute to up to 50% of all cases [1]. The most severe form of male infertility is termed azoospermia in which no sperm are identified in the ejaculate [2]. Spermatogenesis, the process by which male germ cells differentiate into mature spermatozoa, is essential for male fertility. Treatment options available for males with non-obstructive azoospermia (NOA) are limited to surgical sperm retrieval, which is only successful in approximately 50% of cases leaving the other 50% of males without options for biological paternity.

A novel potential therapeutic direction would be to overcome the abnormalities in defective spermatogenesis to support testicular cells in vitro to coordinate proliferation and differentiation of spermatogonial stem cells to mature spermatozoa. To facilitate this process, we hypothesize that some of the existing drug could be considered for therapeutic repurposing in order to attenuate the expression of critical genes and to promote successful and complete spermatogenesis in vitro. In this cheminformatics study, we developed a machine learning pipeline that integrates single-cell transcriptomic data and high-throughput gene perturbation data with small molecule molecular descriptors in order to identify such potentially repurposable therapeutics from DrugBank. The developed deep learning models achieved ROC–AUC values predominantly ranging from 0.6 to 0.8 and outperformed conventional machine learning models in the HA1E cell line benchmark. Virtual screening identified several compounds predicted to modulate gene expression toward the profiles of later-stage germ cell populations. Notably, menthone ranked among the top candidates in three marker-defined comparisons, and its previously reported protective effects against sperm DNA damage in an animal model further support its prioritization. These findings highlight the potential of our computational framework to identify candidate compounds for experimental investigation of spermatogenesis.

**Scientific Contribution:** Deep learning model incorporating molecular fingerprints and gene ontology features were constructed for human cell lines using the Library of Integrated Network-Based Cellular Signatures (LINCS) Level 5 perturbation dataset. The models were used to evaluate DrugBank compounds against differentially expressed genes from six marker-defined cell-population comparisons. Compounds were ranked by predicted regulation in the direction of the second population in each comparison. Models, quantifying upregulation of genes achieved ROC–AUC values predominantly ranging from 0.6 to 0.8. On the HA1E cell line benchmark, the DNN achieved an AUC of 0.76, compared with 0.69 for Random Forest and 0.64 for Support Vector Machine models.

Using the developed models, we ranked DrugBank entries based on their predicted regulatory effects matching the desired expression directions of selected differentially expressed genes. Candidate compounds were prioritized for marker-defined comparisons, with menthone ranking among the top candidates in triplicates. Previously reported effects of menthone on sperm DNA integrity in an animal model provide additional biological context for future in-depth prioritization.

## Introduction

In recent years, machine learning has been extensively applied to model gene expression dynamics in developmental and regenerative contexts, offering quantitative frameworks for predicting transcriptional outcomes of biological perturbations ([3], [4], [5], [6]). Among those, deep chemogenomic models have been developed to predict gene regulatory effects of small molecules across diverse cell types. Thus, in our previous work, we developed a deep learning framework that integrated molecular fingerprints, gene ontology annotations and cell-line descriptors to predict compound-associated gene regulation using LINCS perturbation data. We applied this framework to prioritize compounds predicted to upregulate pro-longevity genes or downregulate anti-longevity genes [7]. This study provided a methodological basis for the present work, in which we examine compound-associated expression changes in genes identified from marker-defined germ cell populations.

Human adult spermatogenesis relies on a finely tuned balance between spermatogonia stem cell self-renewal, differentiation, and dynamic interactions with the surrounding. Thus, Guo et al. conducted single-cell RNA sequencing (sRNA-seq) on approximately 7,000 testicular cells from three healthy adult men at peak reproductive age [8]. This dataset represents a high-resolution transcriptomic landscape of human spermatogenesis, revealing discrete transcriptional states among self-renewing and differentiating spermatogonia, as well as distinct populations of cells including Leydig, Myoid, Sertoli, endothelial cells, and macrophages. Another extensive gene expression dataset the Connectivity Map (CMap) [9], was introduced in 2006 to help identifying relationships among genes, drugs, and diseases by comparing gene expression signatures with reference perturbations. CMap has since become widely used in drug discovery to identify compounds that induce similar transcriptional changes to known drugs. Building on CMap’s success, the NIH launched the Library of Integrated Network-based Cellular Signatures (LINCS), a next-generation platform offering high-throughput gene expression profiles at lower cost. LINCS, hosted in the NCBI Gene Expression Omnibus (GEO), comprises over one million gene perturbation profiles induced by thousands of small molecules across diverse cell types and conditions.

Previous applications of computational drug screening in oncology and aging research [7] motivated us to examine whether perturbation-trained models could prioritize compounds for spermatogenesis-associated expression changes. Hence, we combined differential expression profiles from human testis single-cell RNA sequencing with cell-line-specific predictions derived from LINCS perturbation data [Figure 1]. The screening analysis focused on six comparisons between marker-defined germ cell populations. For each comparison, we prioritized compounds predicted to shift the selected genes toward the expression profile of the second population.

**Figure 1.**
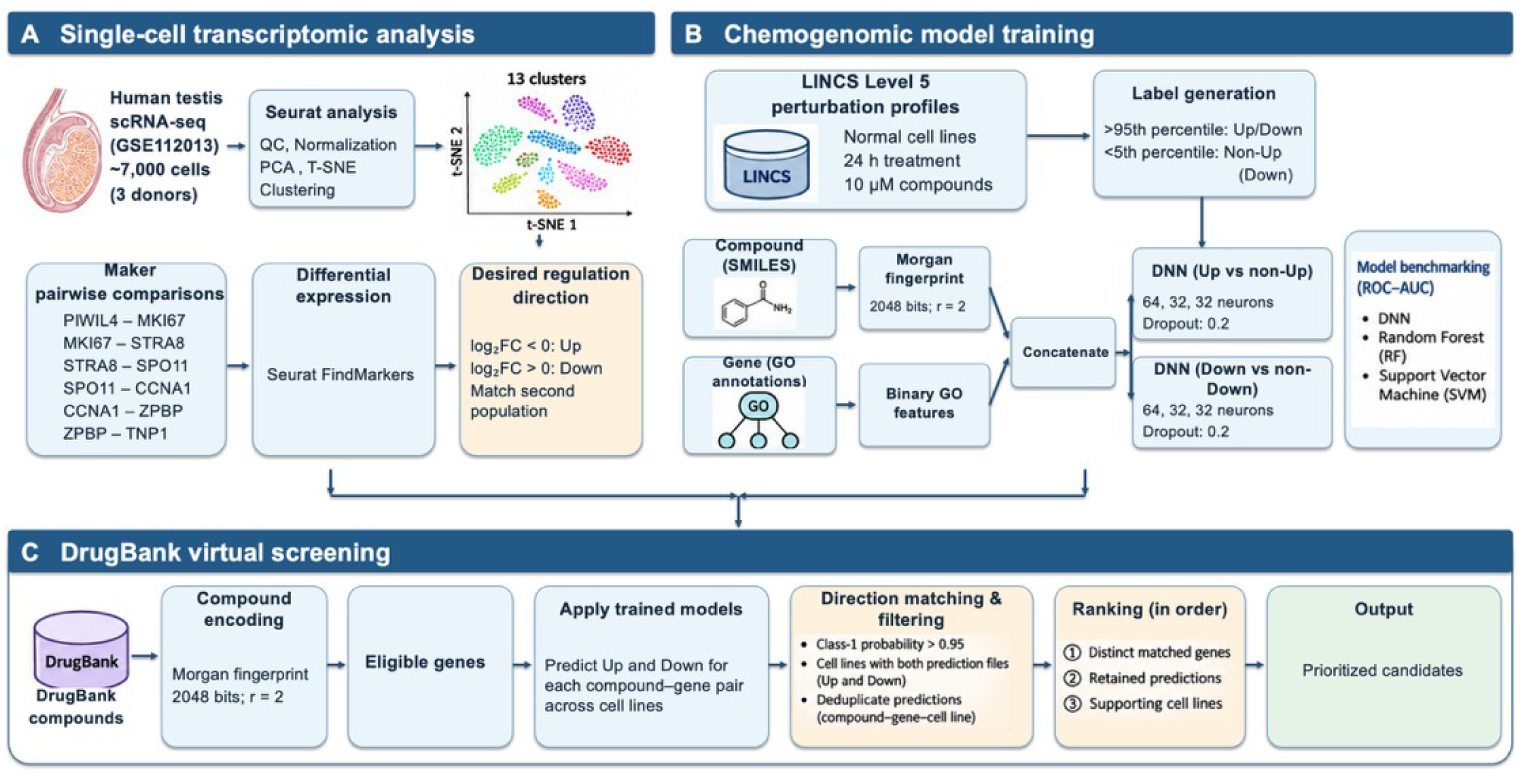
Overview of the computational pipeline for spermatogenesis-associated drug repurposing.

Direct queries of LINCS are limited to the compounds and experimental conditions represented in the database. We therefore evaluated deep neural networks (DNNs), random forests (RFs), and support vector machines (SVMs) using molecular descriptors and gene ontology annotations to predict compound-associated gene regulation. For each of the six differential expression comparisons, we aggregated direction-matched compound–gene predictions across cell-line-specific DNNs to rank candidate compounds.

## Methods

### Overall computational workflow

The overall computational pipeline is illustrated in Figure 1. The workflow consists of three major components: (1) single-cell transcriptomic analysis to identify differentially expressed genes and their desired regulatory directions across marker-defined germ cell populations; (2) development of cell-line-specific deep learning models using LINCS perturbation profiles, molecular fingerprints, and gene ontology descriptors; and (3) virtual screening and prioritization of DrugBank compounds based on their predicted regulatory effects on spermatogenesis-associated genes.

### Single-cell transcriptomic dataset from the Human Testis Cell Atlas

To dissect the transcriptional dynamics of human spermatogenesis at single-cell resolution, we leveraged the GSE112013 dataset, which profiles ∼7,000 testicular cells from three healthy adult donors [8]. Using Seurat, we processed donor-specific UMI count matrices to construct individual objects, applying standard quality control filters (e.g., >500 genes per cell, <20% mitochondrial reads), followed by normalization, scaling, and dimensionality reduction via PCA and t-SNE. After merging replicates, unsupervised clustering identified 13 transcriptionally distinct cell populations, which were annotated based on known marker gene expression to reflect key testicular cell types—including germ cell subpopulations (e.g., Spermatogonia, Spermatocytes, Spermatids) and somatic niche cells (e.g., Sertoli, Leydig, Myoid, Endothelial, Macrophages).

### Identification of cluster-specific marker genes

We used Seurat module in R [10] to identify cluster-specific markers and compared marker expression across the annotated cell populations. For the screening analysis, cells with detectable expression of the respective marker were assigned to each marker-defined group. The six pairwise comparisons were PIWIL4 versus MKI67, MKI67 versus STRA8, STRA8 versus SPO11, SPO11 versus CCNA1, CCNA1 versus ZPBP, and ZPBP versus TNP1. Cells expressing both markers in a pair were assigned to the second group by the sequential group-assignment procedure. These comparisons describe expression differences between marker-defined populations and do not constitute lineage tracing.

### Generation of small-molecule perturbation profiles

LINCS perturbation signatures reflect on how cells respond to a wide range of genetic and environmental perturbations and enables potential insights into cellular signaling pathways that could support the development of therapeutic strategies restoring disrupted biological responses to normal functioning. It supports drug discovery efforts through the identification of off-target effects and the early elimination of unsuitable therapeutic candidates. The LINCS beta dataset currently includes over 1.5 million gene expression signatures spanning approximately 5,000 small molecules and more than 10,000 genes across 77 cell lines. This large-scale dataset enables the application of computational methods, such as deep neural networks, to uncover gene regulatory patterns and predict adverse drug effects. In our study, we utilized high-throughput gene expression data annotated as “normal” (as opposed to “tumor”) from the LINCS beta dataset and to consistency and manage data dimensionality, we retained only those perturbation profiles with 24-hour treatment durations and excluded samples with drug concentration units other than “µM”.

### Features representation of genes and compounds

Features representation served as a critical role in deep learning (DL) models for it to learn meaningful patterns from data points. Common feature generation techniques for biology descriptors include one-hot encoding[11], image feature extraction[12] and data normalization and scaling [13]. The primary objective of feature engineering is to transform raw data into formats that are interpretable for machine learning models. Below are the representations utilized in the study.

### Gene descriptors

Gene ontology (GO) terms have been widely used in recent drug discovery applications [14] [15]. The GO terms consist of a set of categories that describe the gene functions in cellular components, biological processes, and molecular functions. Thus, R package “ontologySimilarity” was built for comparing gene semantic similarity as encapsulated by the GO annotations, including nearly 20,000 terms that relate to all branches of gene ontology. The gene ontology descriptors for the spermatogenesis related human genes across different stages in LINCS beta were generated to a list of binary integers using one-hot encoding with R program that resulted in 153 GO features in the final standard dataset [Figure 1]. Our previous work already demonstrated the efficacy of using GO terms as gene descriptors in machine learning models, especially with deep learning architectures[7]. Hence, in this work we adopted a similar approach for encoding genetic information into deep models.

### Morgan fingerprints

Compound fingerprints are embedded representations that encode the structural and chemical features of molecules into a fixed-length vector format, facilitating the efficiency in computational machine learning structures. Typically, fingerprints translate the presence or absence of specific substructures, patterns, or physicochemical properties within a molecule into a binary or numerical array. In this study, we utilized Morgan fingerprints to represent small molecules from the LINCS beta dataset using RDKIT package in Python, which constructs fingerprints by iteratively hashing atom environments based on their neighboring connectivity within a specified radius. Increasing the radius parameter allows the fingerprint to capture larger and more complex molecular fragments, thereby expanding the chemical feature space. For this work, we set the radius to 2, enabling the encoding of atom neighborhoods up to two bonds away, and generated 2048-bit fingerprint vectors for each molecule using canonical SMILES representations. These fingerprints provided an informative structural descriptor set, supporting subsequent predictive modeling tasks aimed at linking chemical structure to gene expression perturbation profile.

### Deep modeling

We constructed fully connected feedforward deep neural networks (DNNs) to predict compound-induced gene regulation, with separate models for upregulation and downregulation in each cell line. Each compound–gene pair was represented by a concatenated feature vector consisting of a 2048-bit Morgan fingerprint and 153 binary gene ontology (GO) features, resulting in a 2201-dimensional input vector. The network architecture consisted of three fully connected hidden layers containing 64, 32, and 32 neurons, respectively, with dropout (rate = 0.2) to mitigate overfitting. The output layer consisted of two neurons with Softmax activation, representing upregulation versus non-upregulation or downregulation versus non-downregulation, depending on the model (Figure 2). Training labels were derived from LINCS Level 5 perturbation profiles. Gene expression values above the 95th percentile and below the 5th percentile were used to identify upregulated and downregulated genes, respectively. A voting scheme was applied across replicate measurements to determine the final classification labels.

**Figure 2.**
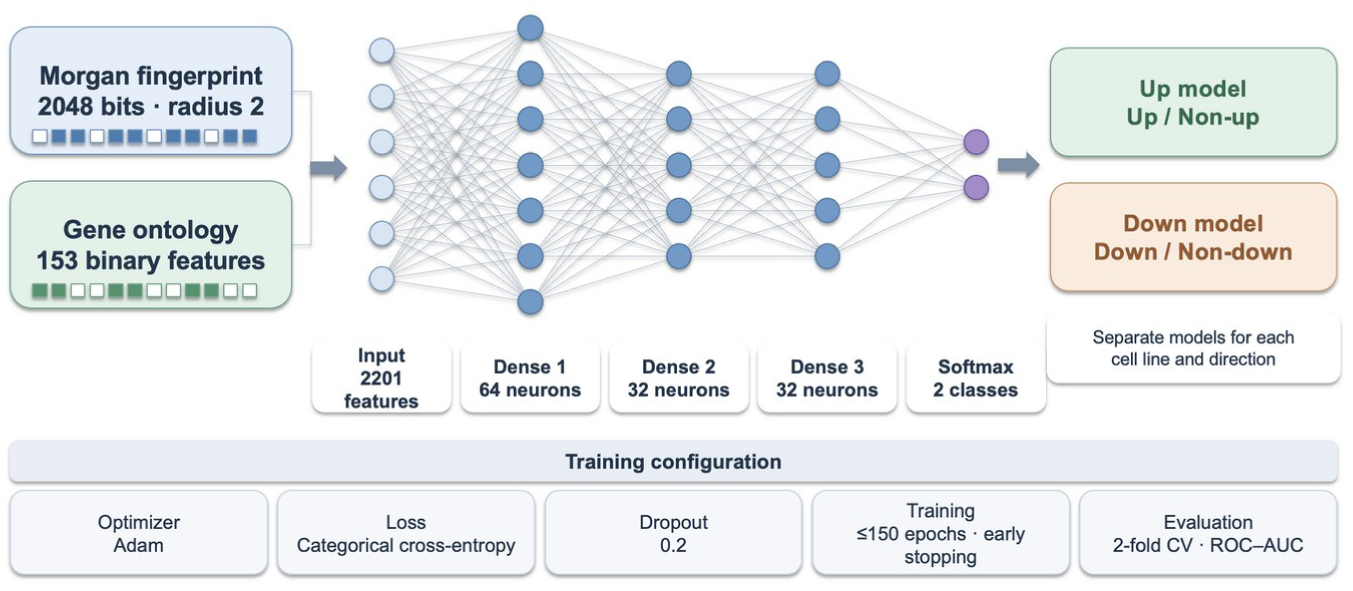
Architecture of the cell-line-specific deep neural networks for predicting compound-induced gene regulation.

The models were trained using the Adam optimizer with categorical cross-entropy as the loss function. A two-fold cross-validation strategy was employed, with a maximum of 150 training epochs and early stopping based on validation loss. Predictive performance was evaluated on held-out test sets using the area under the receiver operating characteristic curve (ROC–AUC).

### Model benchmarking

To validate the performance of our deep neural network (DNN) model, it is crucial to select benchmark models that are widely acknowledged in the field. Among these, state-of-the-art machine learning algorithms such as Random Forest [16] and Support Vector Machines (SVM) [17] are particularly noteworthy for their effectiveness in classifying data points into categories. To evaluate the predictive performance of the deep neural network (DNN), we compared it with two conventional machine learning methods: Random Forest (RF) and Support Vector Machine (SVM). All three models were evaluated for predicting compound-induced gene regulation using molecular fingerprints and gene ontology descriptors. Model performance was assessed using the area under the receiver operating characteristic curve (ROC–AUC), allowing a direct comparison of their classification performance.

### Random Forest

Random forest is an ensemble learning method that binds multiple decision trees for training and votes their outputs for final predictions. Using randomly selected sub features, each tree in the random forest system makes a prediction independently, the randomness enables the random forest to capture various patterns within the data. This method is ideal as our benchmark model for predicting gene expression responses, as it classifies multi response types by dividing the feature space into different classes. It is particularly effective handling complex relationships with large variables data points by enhancing robustness and preventing overfitting, given its assembling nature of having numerous for independent predictions.

### Support Vector Machines

SVM is a supervised learning model that classifies datapoints by optimizing a hyperplane (N dimensional space) that maximizes the distance between different classes. Those closest data samples are called support vectors for each class, and the goal is to find the decision boundary that maximizes the margin between those support vectors. The decision boundary will be a straight line in binary classification problems if a linear relationship is caught between labels and features, and a higher dimensional hyperplane will be utilized when datapoints are not linearly separable. To handle the non-linearity of datapoints. Here we applied non-linear SVM that utilizes kernel function and brings dataset to a higher dimension, where again a straight line can be achieved separating different classes linearly. In this paper, we measured the performance using Random Forest and SVM on drug-gene pairs for different cell lines using identical embedded molecular descriptors and gene ontology terms. By comparing their performance metrics obtained from our deep learning model and benchmark models, we aim to gain insights into the strengths and limitations of each approach.

### DrugBank screening

We summarized DNN predictions for DrugBank compounds separately for each of the six marker-defined comparisons. The top 50 genes in each differential expression table were selected. Log2 fold changes were calculated as the expression level in the first marker-defined population relative to the second. To match the second population, genes with positive log2 fold changes were assigned to the Down prediction set and genes with negative log2 fold changes to the Up prediction set.

For each comparison, we included only cell lines with both Up and Down prediction files and retained class-1 probabilities >0.95, class positive was interpreted as regulation in the corresponding model direction. We deduplicated compound–gene direction combinations and ranked compounds by the number of distinct genes with retained direction-matched predictions, followed by the number of retained predictions and supporting cell lines, all in descending order. Rankings were calculated within each comparison. Table 1 reports top candidates per assessable comparison and the number of supporting cell lines relative to the number evaluated.

**Table 1.** Compounds prioritized for directional expression matching across spermatogenic cell-population comparisons.

| **Comparison** | **Compound (DrugBank ID)** | **Direction-matched genes** | **Genes** | **Hits** | **Cell lines** |
|---|---|---|---|---|---|
| PIWIL4+ vs. MKI67+ | Meperidine (DB00454) | Up: DNMT1; LRPAP1; TOP2A; Down: ID2; RPS6 | 5 | 25 | 7 / 11 |
| PIWIL4+ vs. MKI67+ | Ethoheptazine (DB08988) | Up: DNMT1; LRPAP1; TOP2A; Down: ID2; RPS6 | 5 | 25 | 7 / 11 |
| PIWIL4+ vs. MKI67+ | Dimethylphthalate (DB13336) | Up: DNMT1; LRPAP1; TOP2A; Down: ID2; RPS6 | 5 | 24 | 7 / 11 |
| MKI67+ vs. STRA8+ | Menthone (DB15920) | Down: BIRC5; STMN1; UBE2C | 3 | 28 | 11 / 15 |
| MKI67+ vs. STRA8+ | 2-AMINO-N,N-BIS(PHENYLMETHYL)-1,3-OXAZOLE-5-CARBOXAMIDE (DB08315) | Down: BIRC5; STMN1; UBE2C | 3 | 26 | 11 / 15 |
| MKI67+ vs. STRA8+ | 1-(5-TERT-BUTYL-1,3,4-OXADIAZOL-2-YL)-2-(METHYLAMINO)ETHANONE (DB08576) | Down: BIRC5; STMN1; UBE2C | 3 | 26 | 11 / 15 |
| STRA8+ vs. SPO11+ | Menthone (DB15920) | Up: TERF2IP; Down: PAFAH1B3; TLE1 | 3 | 32 | 12 / 15 |
| STRA8+ vs. SPO11+ | 2,3-Dimethyl-1,4-naphthoquinone (DB07669) | Up: TERF2IP; Down: PAFAH1B3; TLE1 | 3 | 30 | 11 / 15 |
| STRA8+ vs. SPO11+ | 2-Methyl-2-propanyl [(1R)-2-methyl-1-(1,3,4-oxadiazol-2-yl)propyl]carbamate (DB08336) | Up: TERF2IP; Down: PAFAH1B3; TLE1 | 3 | 29 | 12 / 15 |
| SPO11+ vs. CCNA1+ | Menthone (DB15920) | Up: CCNA1; Down: HPRT1; SMC3; SNX6 | 4 | 39 | 13 / 15 |
| SPO11+ vs. CCNA1+ | Levetiracetam (DB01202) | Up: CCNA1; Down: HPRT1; SMC3; SNX6 | 4 | 39 | 12 / 15 |
| SPO11+ vs. CCNA1+ | Etiracetam (DB11868) | Up: CCNA1; Down: HPRT1; SMC3; SNX6 | 4 | 39 | 12 / 15 |
| CCNA1+ vs. ZPBP+ | (3S,6S)-3,6-bis(4-hydroxybenzyl)piperazine-2,5-dione (DB08761) | Up: ATG3; KDELR2; PSMG1; RPL39L; SCCPDH; SYPL1; TBPL1 | 7 | 58 | 11 / 15 |
| CCNA1+ vs. ZPBP+ | Phenindione (DB00498) | Up: ATG3; KDELR2; PSMG1; RPL39L; SCCPDH; SYPL1; TBPL1 | 7 | 57 | 12 / 15 |
| CCNA1+ vs. ZPBP+ | Seletracetam (DB05885) | Up: ATG3; KDELR2; PSMG1; RPL39L; SCCPDH; SYPL1; TBPL1 | 7 | 57 | 10 / 15 |

## Results

### Single-cell transcriptomic clustering

To characterize germ cell populations (spermatogonia, spermatocytes, and spermatids) and somatic cell populations (Sertoli, Leydig, myoid, endothelial cells, and macrophages) within the human testis, we processed single-cell RNA-sequencing data from the GSE112013 dataset. After quality control step, where we removed cells with low RNA content and high mitochondrial transcript percentages, we normalized and integrated UMI count tables from multiple donors into a unified Seurat object. Then we identified the top 5,000 highly variable genes using the variance stabilizing transformation (VST) method and performed dimensionality reduction using principal component analysis (PCA) followed by t-distributed stochastic neighbor embedding (t-SNE) on the top 15 principal components. Clustering analysis (resolution = 0.3) revealed distinct transcriptional cell populations, which were visualized as discrete clusters in the resulting t-SNE plot [Figure 3]. This figure illustrates the estimated cellular heterogeneity and has served as the basis for subsequent germ cell stage annotation and marker gene selection.

**Figure 3.**
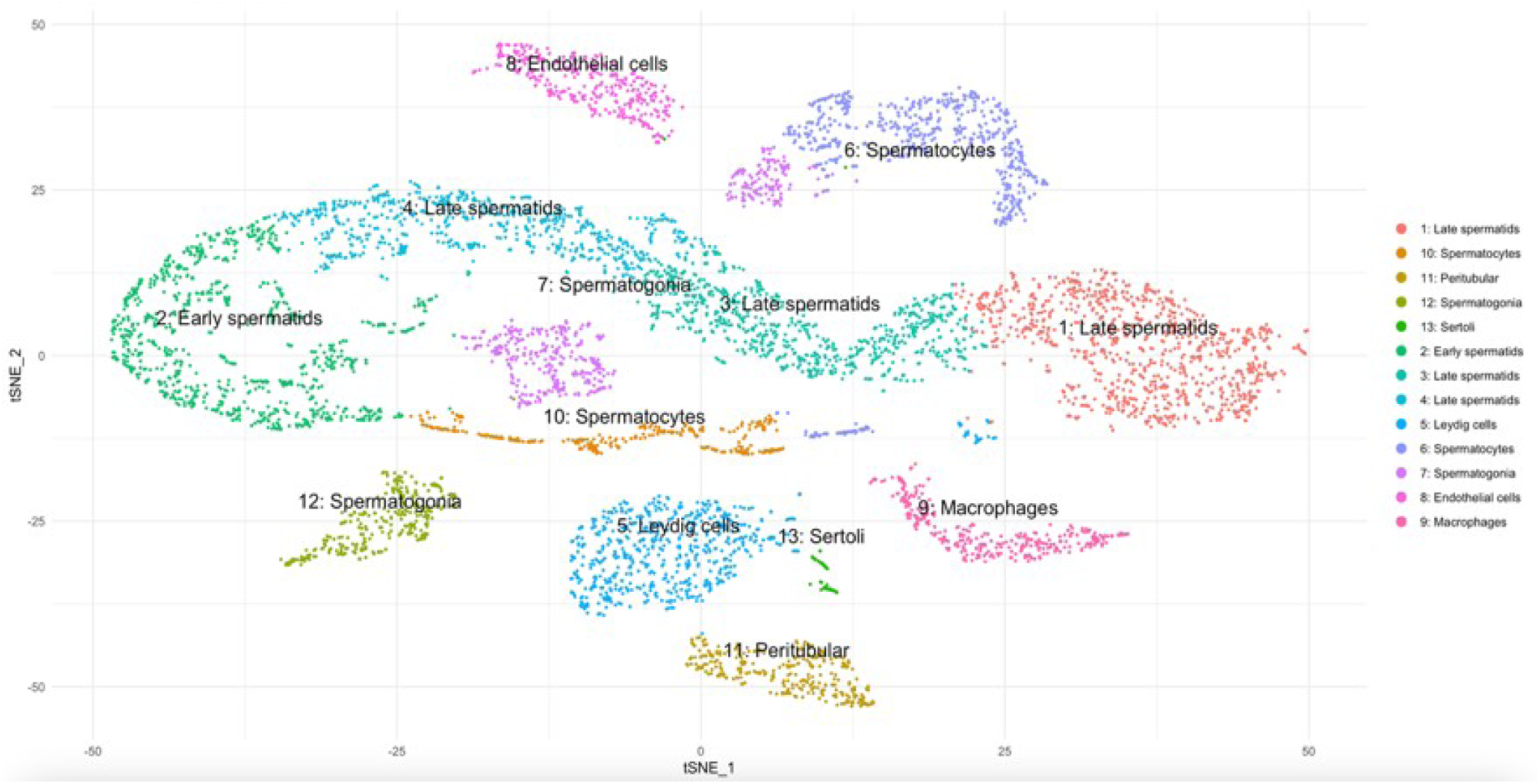
t-SNE visualization of single-cell transcriptomes from human testis samples across multiple donors. Cells are grouped into transcriptionally distinct clusters based on expression of the top 5,000 highly variable genes.

### Identification of stage-specific transcriptional spermatogenesis transitions

To delineate the progression of spermatogenesis at the single-cell level, we examined the expression of key stage-specific markers in pairwise comparisons across developmental transitions:

1. PIWIL4 vs. MKI67: PIWIL4 marks undifferentiated spermatogonia stem cells, while MKI67 identifies proliferating cells. This comparison distinguishes quiescent stem cells from actively dividing spermatogonia.
2. MKI67vs. STRA8: MKI67 cells represent proliferating spermatogonia, whereas STRA8 expression indicates a commitment to differentiation. This comparison captures the transition from proliferation to early differentiation in spermatogonia.
3. STRA8 vs. SPO11: STRA8 marks differentiating spermatogonia, and SPO11 is expressed in early to mid-primary spermatocytes, highlighting the onset of meiosis.
4. SPO11 vs. CCNA1: This comparison tracks progression from early/mid primary spermatocytes (SPO11+) to late primary or secondary spermatocytes (CCNA1+), marking meiotic advancement.
5. CCNA1 vs. ZPBP: CCNA1 late spermatocytes give rise to ZPBP+ early round spermatids, indicating meiotic exit and the beginning of spermiogenesis.
6. ZPBP vs. TNP1: ZPBP expression characterizes round spermatids, while TNP1 marks elongating and elongated spermatids, reflecting chromatin remodeling during late spermiogenesis.

For each marker pair, we compared the two assigned groups using Seurat FindMarkers. Marker positivity was defined by non-zero expression, with cells positive for both markers assigned to the second group. The analysis used min.pct = 0.25 and logfc.threshold = 0.25. Adjusted p-values were retained in the differential expression output. Positive average log2 fold changes indicated higher expression in the first group, and negative values indicated higher expression in the second. Screening directions were assigned from these signs as described in the DrugBank screening methods.

### DNN model performance

Consequently, we have constructed a drug–gene feature matrix to train a DNN model (Figure 2) for predicting gene regulation effects under compound perturbation conditions for cell lines annotated as “normal” in the LINCS Beta metadata. Gene expression endpoints were obtained from the Level 5 GCTX file, which contains normalized expression profiles for approximately 5000 small molecules, and the corresponding doses, cell types, and time points. To keep the integrity of the training data, only data for normal cell treated for 24-hour treatments with 10 µM of compounds were retained. To obtain an integrated feature vector for drug-gene pairs, each compound was encoded using a 2048-bit Morgan fingerprint combined with gene annotations as the model input, as illustrated by Figure 2. To convert continuous gene expression values into classification labels, we used percentile-based thresholds, i.e. the expression values above the 95th percentile was labeled as upregulated while values below the 5th percentile were labeled as downregulated to ensure a binary classification in training. A voting scheme was used to assign the final class label for each gene across multiple replicates, ensuring robustness to variability.

We constructed a fully connected feedforward neural network model for each cell line on up/down regulation effects respectively, as shown on Figure 2. The model receives as input a concatenated feature vector composed of 2048-bit Morgan fingerprints for small molecules and binary GO annotations for target genes. Each DNN model takes an input layer equal in size to the input feature vector dimension, followed by three hidden layers and a random dropout (rate = 0.2) to mitigate overfitting. The output layer used SoftMax activation for binary classification (upregulation vs. not upregulated or downregulation vs. not downregulated). The model is computed using the categorical cross-entropy loss function and optimized with the Adam optimizer. We applied a 2-fold cross-validation strategy to ensure the results robustness. Models were trained for up to 150 epochs, with early stopping to prevent overfitting based on validation loss. After the training, each model was evaluated on a held-out test set, and results were averaged across folds to obtain robust performance estimates. The ROC AUC values ranged predominantly between 0.6 and 0.8 across all cell lines, indicating modest classification performance. Notably, the number and distribution of data points varied across cell lines, which may contribute to performance variability (Figure 4).

**Figure 4.**
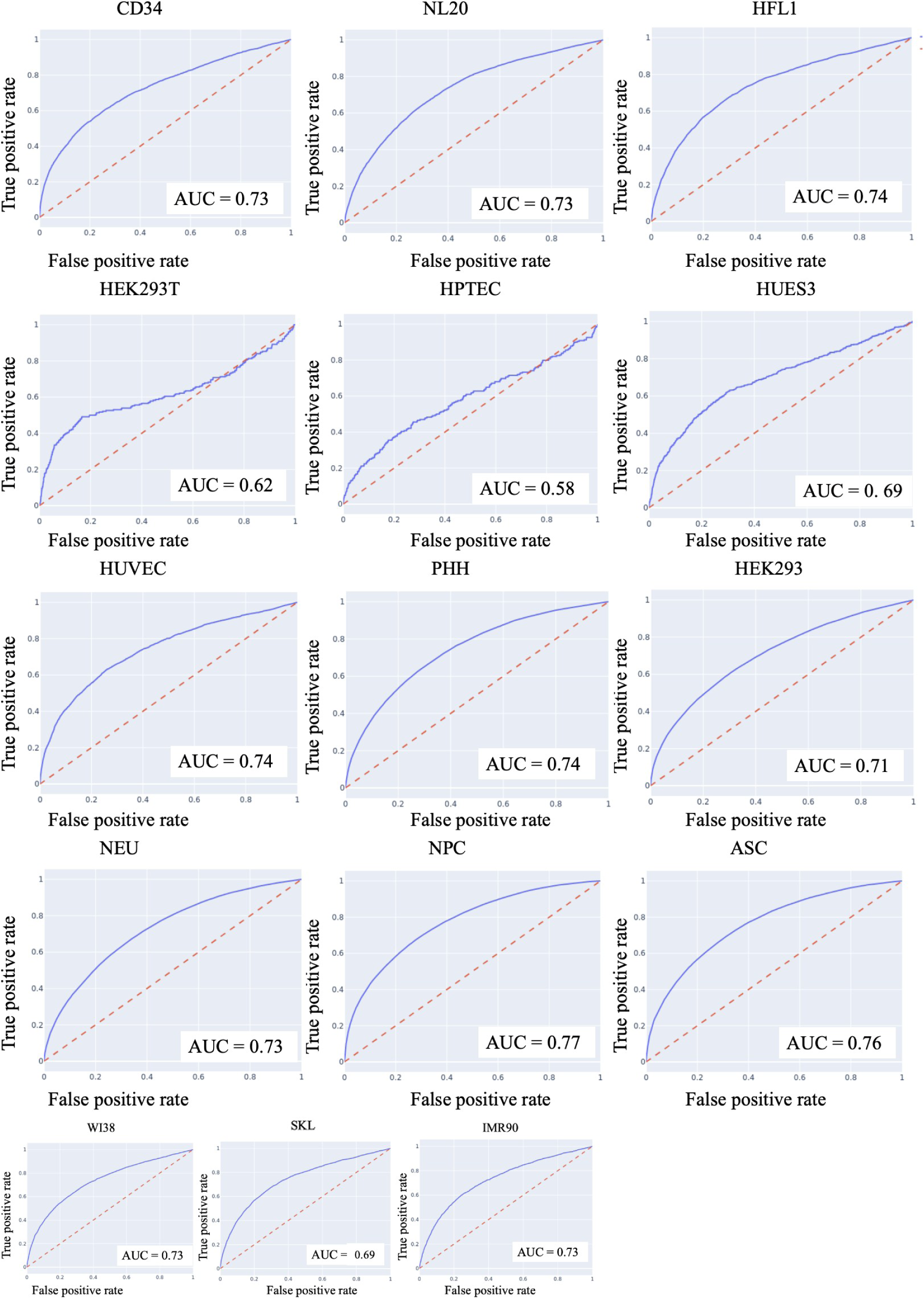
ROC curves on the performance of DNN models for predicting Up/Non-up regulation per cell line.

### Benchmark model performance

To evaluate the performance of the developed models, we employed two widely used machine learning algorithms: Support Vector Machine (SVM) and Random Forest (RF). These models were selected for their robustness in handling classification tasks and their ability to provide interpretable results.

To evaluate the predictive capacity of different machine learning approaches on the HA1E cell line, we benchmarked a RF classifier, a SVM method and a deep neural network (DNN) using ROC–AUC as the performance metric (Figure 5). The DNN achieved the strongest performance with an AUC of 0.76, showing a clear improvement over the other two methods that yielded AUC of 0.69 and 0.64. These results suggest that although traditional machine learning methods capture some predictive signal, the DNN model more effectively leverages the high-dimensional drug–gene feature space to distinguish regulatory outcomes.

**Figure 5.**
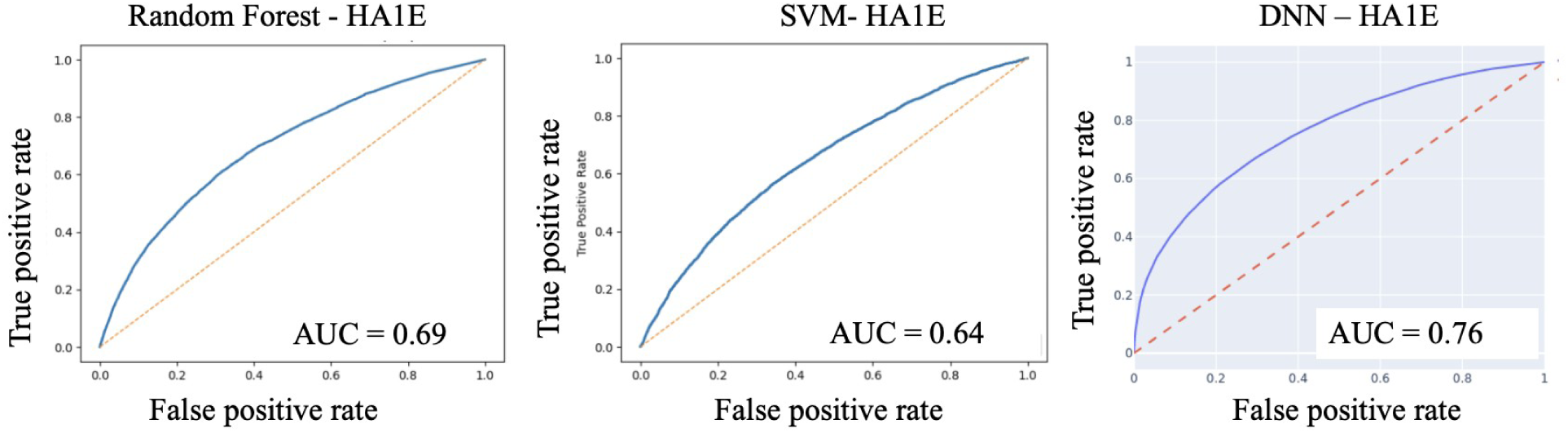
Benchmark performance comparison of Random Forest, SVM, and DNN models on the HA1E cell line.

### Drug screening and repurposing

We evaluated the predicted ability of DrugBank compounds to modulate gene expression in the desired regulatory direction across six marker-defined comparisons representing spermatogonial, meiotic, and post-meiotic stages of spermatogenesis: PIWIL4–MKI67, MKI67–STRA8, STRA8–SPO11, SPO11–CCNA1, CCNA1–ZPBP, and ZPBP–TNP1. Thus, Table 1 summarizes the three highest-ranked compounds for each of the five assessable comparisons. Of the 50 marker genes selected per comparison, 5, 3, 3, 4, and 7 overlapped with the 978 LINCS landmark genes in PIWIL4–MKI67, MKI67–STRA8, STRA8–SPO11, SPO11–CCNA1, and CCNA1–ZPBP, respectively (Figure 6). Compound screening was restricted to these overlapping genes, for which GO feature vectors were available.

**Figure 6.**
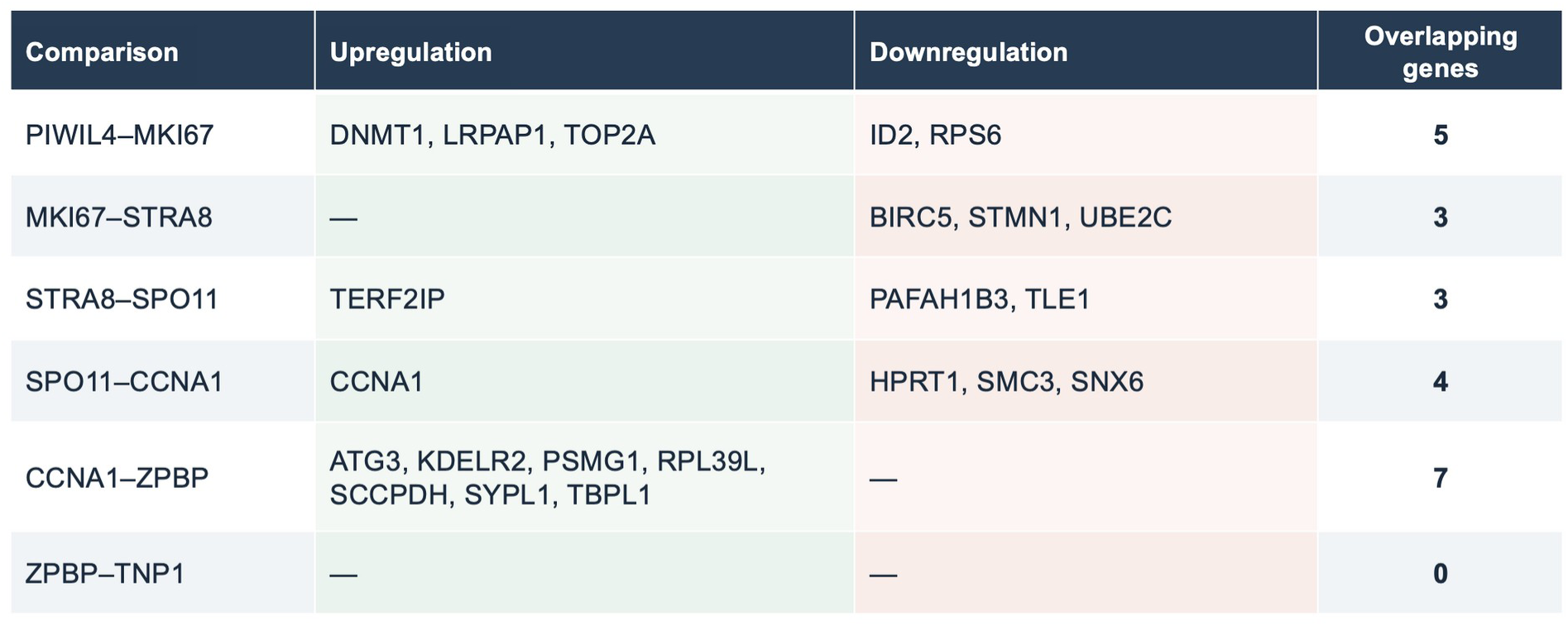
Overlap between selected differentially expressed genes and LINCS landmark genes across six marker-defined comparisons.

When comparing PIWIL4-positive versus MKI67-positive cells, Meperidine (DB00454), Ethoheptazine (DB08988), and Dimethylphthalate (DB13336) each demonstrated direction-matched predictions for five genes. These predictions comprised upregulation of DNMT1, LRPAP1, and TOP2A and downregulation of ID2 and RPS6. Meperidine and Ethoheptazine each had 25 retained predictions, whereas Dimethylphthalate had 24. Each compound was supported in 7 of 11 evaluated cell lines.

When comparing MKI67-positive versus STRA8-positive cells, Menthone (DB15920), DB08315, and DB08576 were prioritized for predicted downregulation of BIRC5, STMN1, and UBE2C. Menthone had 28 retained predictions, and the other two compounds each had 26. All three were supported in 11 of 15 evaluated cell lines.

For STRA8-positive versus SPO11-positive cells, Menthone, 2,3-Dimethyl-1,4-naphthoquinone (DB07669), and DB08336 each had predictions for upregulation of TERF2IP and downregulation of PAFAH1B3 and TLE1. Their retained prediction counts were 32, 30, and 29, with support in 12, 11, and 12 of 15 cell lines, respectively.

For SPO11-positive versus CCNA1-positive cells, Menthone, Levetiracetam (DB01202), and Etiracetam (DB11868) each had 39 retained predictions involving upregulation of CCNA1 and downregulation of HPRT1, SMC3, and SNX6. Menthone was supported in 13 of 15 cell lines, and Levetiracetam and Etiracetam in 12 of 15.

For CCNA1-positive versus ZPBP-positive cells, DB08761, Phenindione (DB00498), and Seletracetam (DB05885) each had predictions for upregulation of seven genes: ATG3, KDELR2, PSMG1, RPL39L, SCCPDH, SYPL1, and TBPL1. DB08761 had 58 retained predictions across 11 of 15 cell lines. Phenindione and Seletracetam each had 57, with support in 12 and 10 cell lines, respectively.

For ZPBP-positive versus TNP1-positive cells, there is insufficient overlap between the selected marker genes and the genes supported by the screening models.

Collectively, these results demonstrate that the screening framework can identify compounds predicted to modulate multiple spermatogenesis-associated genes in the desired regulatory directions across different cellular contexts. The repeated prioritization of certain compounds across multiple marker-defined comparisons suggests their potential to influence transcriptional programs associated with different stages of spermatogenesis, providing a rationale for their selection for further experimental investigation.

Menthone ranked among the top compounds in three comparisons: MKI67–STRA8, STRA8–SPO11, and SPO11–CCNA1, making it one of the most consistently prioritized compounds in our screening analysis. This naturally occurring monoterpene ketone, found in peppermint essential oil, has previously been investigated in a reproductive context. Toghiani et al. reported reduced sperm DNA damage following higher-dose menthone treatment in acyclovir-treated rats, as measured by TUNEL staining [18]. Together with its repeated prioritization across multiple germ cell population comparisons, this finding highlights menthone as an interesting candidate for further investigation in the context of spermatogenesis.

## Discussion

### Limitations

This chemogenomic study immediately highlighted several important limitations that should be considered when interpreting the modeling and screening results. The analysis is constrained by incomplete prediction coverage, as only a subset of the 50 selected maker genes was evaluated in each comparison. The number of cell lines contributing to the rankings also varied across comparisons, limiting their comparability. Moreover, predictions obtained from multiple cell lines should not be treated as independent experimental evidence, particularly because the underlying LINCS perturbation data were generated in cultured cell lines rather than primary germ cells. Consequently, the highly ranked compounds remain computational candidates, requiring rigorous experimental validation in relevant testicular cell systems. Additional uncertainty arises from the computational framework used to define and evaluate the stage-associated expression signatures. Furthermore, marker-based assignment of germ cell populations, including the allocation of double-positive cells to the second group, may influence differential expression estimates and subsequent compound rankings.

Despite the promising initial findings, several other limitations should be considered when interpreting the prioritized drugs. Some of them have been associated with adverse reproductive effect on a systemic level, for example meperidine has been reported to suppress steroidogenesis and spermatogenesis in rats [19,20], while levetiracetam has been linked to reduced sperm parameters in clinical and animal studies, although a recent systematic review found no consistent adverse effects across the evaluated outcomes [21,22,23]. Dimethyl phthalate also presents concerns regarding reproductive toxicity and therapeutic suitability [24,25]. Other compounds, including ethoheptazine, phenindione, and seletracetam, were found to lack direct experimental evidence regarding their effects on spermatogenesis. Importantly, the available literature primarily evaluates reproductive phenotypes rather than the specific gene-regulatory effects predicted by our models. Consequently, the existing literature cannot directly confirm or refute the predicted drug–gene regulatory relationships. Future experimental studies incorporating stage-specific gene-expression profiling and functional assays in relevant germ-cell models would help evaluate these predictions and clarify their biological significance.

## Conclusions

In this study, we applied our previously developed deep learning framework to investigate the predicted regulatory effects of small molecules on spermatogenesis-associated genes. By integrating human testis single-cell transcriptomic data with LINCS-based gene regulation models, we screened DrugBank compounds across six marker-defined germ cell population comparisons. Several compounds were prioritized based on their predicted ability to modulate gene expression toward the profiles of the corresponding later-stage populations. Among the prioritized compounds menthone showed promising evidence of potential relevance to male reproductive function. Notably, Toghiani et al. have previously demonstrated that menthone significantly reduced acyclovir-induced sperm DNA damage and caspase-3 expression in rats [18]. Additionally, an in vitro study reported that *Mentha suaveolens* essential oil, which contains menthone, improved sperm motility and reduced DNA fragmentation [26]. Further evidence from a study of *Mentha spicata* extract found no statistically significant adverse effects on reproductive parameters, fertility, or offspring in male rats at the tested doses [27]. Besides menthone, a recent systematic review and meta-analysis found no significant differences in reproductive hormones, sexual function, or sperm parameters between men receiving levetiracetam and comparison groups [21]. Together, these findings provide preliminary biological context for selected computationally prioritized compounds and support further investigation on their potential roles in spermatogenesis-associated pathways.

The developed chemogenomic DNN models demonstrated predictive performance across multiple cell lines, with ROC–AUC values predominantly ranging from 0.6 to 0.8, and outperformed Random Forest and Support Vector Machine models in the HA1E benchmark. Screening of DrugBank compounds yielded prioritized candidates, including meperidine, levetiracetam, phenindione, and seletracetam. Notably, menthone was consistently ranked among the top candidates in three comparisons spanning proliferating spermatogonia and meiotic germ cell populations. Its previously reported effects on sperm DNA integrity in an animal model further support its selection as a candidate for future investigation.

Overall, this study extends an established computational gene regulation framework to spermatogenesis-associated transcriptional signatures and provides a set of prioritized small molecules for subsequent biological evaluation. The identified candidates offer a starting point for investigating pharmacological modulation of gene expression associated with human germ cell development.

## List of abbreviations

AUC, Area under the curve; DL, Deep learning; DNN, Deep neural network; GO, Gene ontology; LINCS, Library of Integrated Network-Based Cellular Signatures; NOA, Non-obstructive azoospermia; PCA, Principal component analysis; RF, Random forest; RNA-seq, RNA sequencing; ROC, Receiver operating characteristic; SVM, Support vector machine; t-SNE, t-distributed stochastic neighbor embedding; TUNEL, Terminal deoxynucleotidyl transferase dUTP nick end labeling;UMI, Unique molecular identifier; VST, Variance stabilizing transformation

## Declarations

### Availability of data and materials

The analysis code and screening results are available at https://github.com/chill-bear/Small-Molecules-on-Spermatogenesis-Associated-Genes.-. The repository includes scripts for differential expression analysis, GO feature construction, model training, and compound screening, together with the gene sets and prediction outputs used to generate Table 1. An accompanying Shiny application allows users to explore predictions by cell line, marker-defined comparison, and regulatory direction.

The human testis single-cell RNA-sequencing dataset is available in the NCBI Gene Expression Omnibus under accession GSE112013 [28].

### Ethics approval and consent to participate

This study was a secondary analysis of publicly available human single-cell RNA sequencing data (GEO accession GSE112013) published by Guo et al. [8]. No participants were recruited and no human tissue samples were collected for the present study. The original publication reports that the samples were obtained from deceased donors who had consented to organ donation for transplantation and research.

### Consent for publication

Not applicable.

### Funding

#### Authors’ contributions

Jiaying You designed the study, conducted the computational analyses, interpreted the results, prepared the figures and tables, and drafted the manuscript. Justin YH. Chan reviewed the literature and screened the top-ranked compounds. Ryan Flannigan supervised the study and reviewed and edited the manuscript. Artem Cherkasov supervised the study and reviewed the manuscript.

## Acknowledgements

Not applicable.

